# Whole-blood and PBMC-based assays reveal hidden inflammatory responses to decellularized materials for heart valve replacement

**DOI:** 10.64898/2026.11.26.769540

**Authors:** Felix Dominick, Victory Ashonibare, Sofia Soler, Christian Hagen, Sebastian Zimmer, Elvira Weber, Artur Lichtenberg, Georg Nickenig, Hug Aubin, Eva Bartok

## Abstract

Reliable assessment of inflammatory activity is essential for the development of biological heart valve materials. However, the responses detected depend critically on the assay system. Following inconsistent and weak responses in standard macrophage assays, we systematically compared human whole blood with isolated immune-cell models to evaluate laboratory-prepared decellularized aortic valves from human donors and clinically used biological valve materials. The laboratory-prepared valves underwent histological and biochemical characterization and were prepared using the same protocol used for ovine aortic valves transplanted *in vivo*. They induced pronounced proinflammatory responses in whole blood and peripheral blood mononuclear cells (PBMCs) compared with clinical valve prostheses, whereas macrophages and THP-1 cells showed little cytokine release for any of the materials. Surface coating was associated with lower levels of selected cytokines but did not eliminate inflammatory activity. PBMCs readily detected proinflammatory activity, while whole blood revealed additional response patterns. In whole blood, fixed bovine and porcine pericardium induced higher expression of selected proinflammatory genes than decellularized human aortic valve tissue. Median IFN-α2 concentrations were highest with the human valve tissue. These findings demonstrate that material characterization does not replace functional assessment of inflammatory activity and that assay selection determines which aspects of the response are captured. PBMC and whole-blood testing provide complementary functional approaches for comparing material preparations. Together, these assays support the evaluation of tissue processing and surface modification in biological heart valve development.

**Impact Statement:** Biological valve materials are commonly assessed using structural and biochemical measurements together with functional assays in isolated immune-cell cultures. We show that pronounced inflammatory potential in human blood can go undetected in macrophage assays and that the use of peripheral blood mononuclear cells or whole blood changes the response profiles observed. Combining whole-blood cytokine measurements with transcriptomic profiling provides additional information for comparing preparations and evaluating scaffold processing and surface functionalization. This approach can support functional screening during the development of tissue-engineered materials.

## Introduction

Decellularized extracellular matrix (dECM) provides a biological scaffold for heart valve replacement, with the aim of restoring mechanical function while supporting repopulation by the recipient’s cells. Decellularization removes donor cells while seeking to retain matrix architecture, mechanical properties, and sites amenable to cell attachment^1^. Decellularized human aortic valve allografts are in clinical use^2^, although residual immune recognition has been documented^3^. These scaffolds and the glutaraldehyde-fixed bovine and porcine pericardial materials used in biological valve prostheses all have immediate contact with the recipient’s blood after implantation. Understanding their interactions with human blood cells is therefore relevant to material development and evaluation.

The inflammatory activity of a scaffold can depend on both its decellularization and subsequent processing. Residual cellular material can alter macrophage responses^4,5^, while additional washing of decellularized dermal matrices reduced cell injury and inflammatory-cell infiltration after implantation^6^. Measurements of cell removal, matrix preservation, and processing residues characterize important scaffold properties, but cannot directly establish how the final preparation interacts with human blood. Functional assessment therefore provides complementary information for evaluating laboratory preparations, clinical materials and subsequent surface modifications.

*In vitro* assessment of dECM commonly uses macrophage cytokine secretion and polarization markers to examine inflammatory and tissue-remodeling responses^7,8^. Other studies have assessed monocytic-cell migration or peripheral blood mononuclear cell (PBMC) proliferation^9,10^. Macrophage cultures can produce useful finding but nonetheless examine cell populations in unnatural isolation. PBMC isolation separates mononuclear cells from granulocytes and donor plasma. Such preparations provide access to specific cellular responses but may omit interactions relevant to acute inflammatory activation at a blood-contacting interface.

Exposure to whole blood enables interactions not possible with cellular fractions. For example, porcine dECM exposed to human plasma produced IgG deposition and classical complement activation, followed by granulocyte adhesion and activation^11^. Other comparisons found inflammatory and thrombogenic activity during blood exposure despite histological cell removal^12^. Whole-blood cultures retain circulating leukocytes, platelets and donor plasma, providing a setting in which cellular and soluble components can interact. Standardized whole-blood stimulation has improved reproducibility across study centers^13^, and whole-blood assays have distinguished cytokine responses to collagen and synthetic implant membranes^14^.

We therefore asked how the choice of assay system affects the detection of inflammatory activity in human dECM and the comparison of responses to clinically used biological valve materials. Combining cytokine measurements with RNA sequencing extends assessment beyond a predefined protein panel and allows inflammatory cytokine and chemokine responses to be examined alongside interferon-associated transcriptional patterns^15^. Here, we compare laboratory-prepared human aortic dECM, with and without fibronectin/stromal cell-derived factor-1α (SDF-1α) functionalization, with clinical human aortic dECM and clinically used glutaraldehyde-fixed bovine and porcine pericardial valve materials. We assess cytokine release in THP-1 cells, monocyte-derived macrophages, PBMCs, and whole blood, and complement these measurements with RNA sequencing of PBMCs and whole blood. Laboratory-prepared dECM elicited pronounced responses in PBMCs and whole blood despite little release of the measured cytokines from macrophages or THP-1 cells, while comparisons of clinical materials revealed response patterns that differed between PBMCs and whole blood. These findings support incorporating functional blood testing alongside material characterization during the development and evaluation of biological valve materials.

## Results

### Preparation, characterization and quality control of decellularized extracellular matrix (dECM)

We prepared decellularized extracellular matrix (dECM) using an established in-house protocol^16,17^ that is also employed to generate grafts for our preclinical ovine aortic valve transplantation studies^18^. For this study, we applied the same protocol to human aortic valve tissue and characterized the resulting dECM preparations before their use in subsequent experiments (Fig. 1).

**Figure 1.**
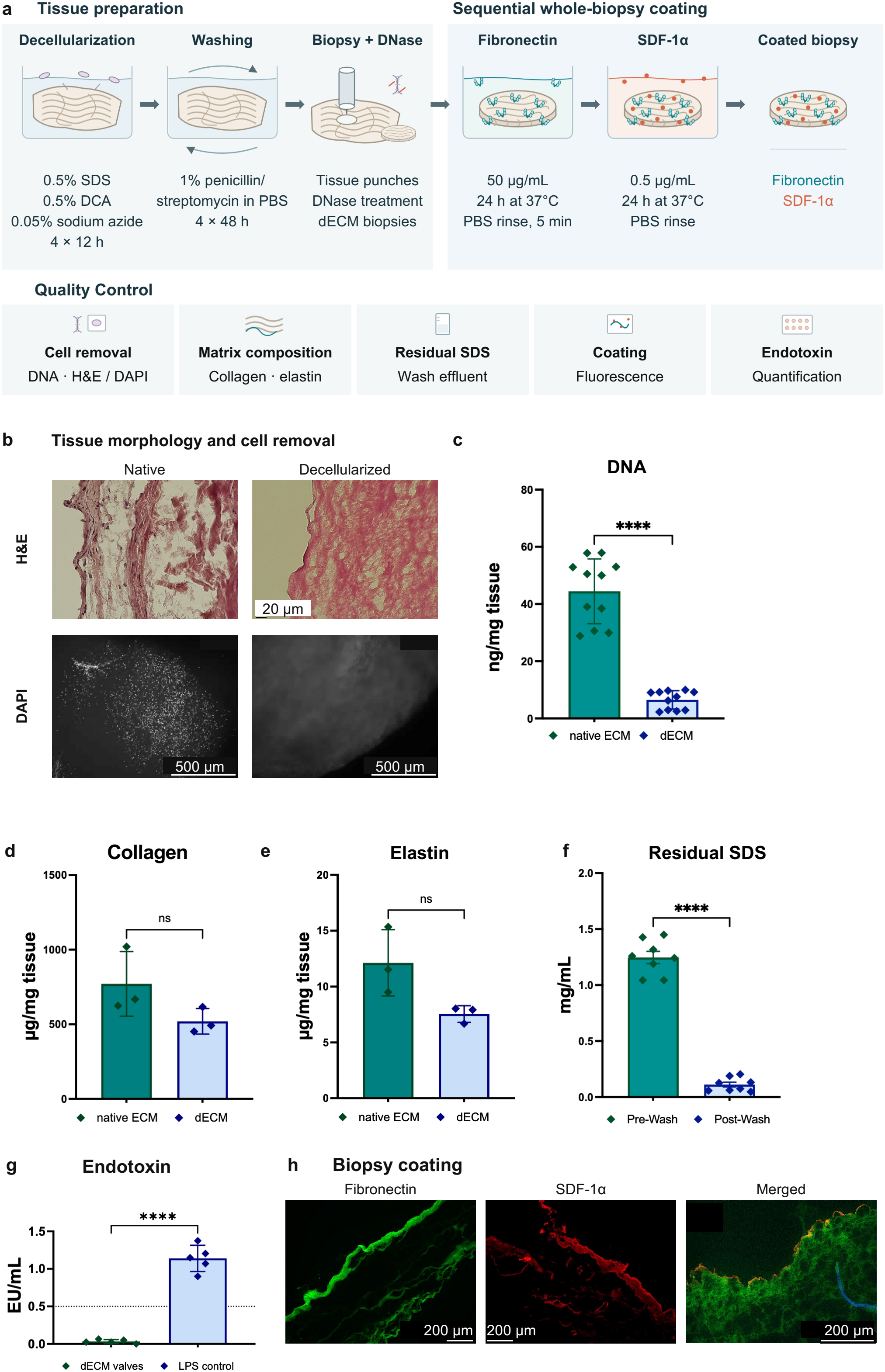
Preparation, characterization, and quality control of decellularized extracellular matrix (dECM). (a) Schematic of the in-house protocol, with detergent-based decellularization, repeated washing, biopsy preparation, and DNase treatment, followed by sequential coating with fibronectin and stromal cell-derived factor-1α (SDF-1α). Quality control assessed cell removal, matrix composition, residual detergent, endotoxin levels, and coating. (b) Representative hematoxylin and eosin (H&E) and DAPI staining of native and decellularized human aortic valve tissue, showing tissue morphology and removal of cellular nuclei. Scale bars: 20 µm (H&E) and 500 µm (DAPI). (c) DNA content in native and decellularized tissue, normalized to wet tissue weight. (d,e) Collagen and elastin contents, respectively, in native and decellularized tissue. (f) Residual sodium dodecyl sulfate (SDS) concentration in wash effluent before and after washing. (g) Endotoxin concentrations in decellularized valves and the lipopolysaccharide (LPS) positive control (150 pg/mL). All dECM samples were below the reference concentration of 0.5 EU/mL, indicated by the dashed line. (h) Representative fluorescence images showing fibronectin (green), SDF-1α (red), and the merged image following combined coating. Scale bars: 200 µm. Bars show means with standard deviations; symbols represent individual measurements (n = 11 per group in c, n = 3 per group in d,e, n = 8 paired measurements in f, and n = 5 per group in g). ****p< 0.0001; ns, not significant.

The preparation comprised four 12-h decellularization cycles using 0.5% sodium dodecyl sulfate (SDS), 0.5% sodium deoxycholate, and 0.05% sodium azide, followed by four 48-h washing cycles in phosphate-buffered saline containing 1% penicillin/streptomycin. Sodium azide and the antibiotic-containing washes provided antimicrobial measures during processing. Biopsy preparation and DNase treatment were incorporated into the workflow to obtain tissue samples for subsequent experiments (Fig. 1a). For combined coating, dECM biopsies were sequentially incubated with fibronectin (50 µg/mL) and stromal cell-derived factor-1α (SDF-1α; 0.5 µg/mL), each for 24 h at 37°C, with intervening and final PBS rinses. Combined fibronectin/SDF-1α coating has previously been investigated in decellularized ovine valve grafts to support host-cell recruitment and graft remodelling^19^.

Quality control assessed cell removal, matrix composition, detergent carryover, and endotoxin contamination. Histological examination showed reduced cellularity after decellularization, accompanied by a marked loss of DAPI-positive nuclei (Fig. 1b). Consistent with these observations, mean DNA content decreased from 44.5 to 6.51 ng/mg tissue (*p* < 0.0001; Fig. 1c). Collagen and elastin remained detectable after processing. Although their mean contents were lower in decellularized tissue, neither difference reached statistical significance (collagen, *p* = 0.136; elastin, *p* = 0.061; Fig. 1d,e). Washing reduced the mean SDS concentration measured in the wash effluent from 1.20 to 0.053 mg/mL (*p* < 0.0001; Fig. 1f). Endotoxin levels in the dECM preparations were well below the 0.5 EU/mL reference concentration, derived from a 20 EU limit per approx.. 10 g valve, a 50 mg biopsy, and a 200 µL elution volume (Fig. 1g).

Finally, fluorescence microscopy verified the presence of the coating components on the dECM. Fibronectin and SDF-1α were detectable in their respective coating conditions, and both signals were present after sequential combined coating (Fig. 1h).

### PBMCs and whole blood reveal inflammatory responses to in-house human dECM

We compared in-house human dECM, with and without FN/SDF-1α coating, with Arise AV ^20^ (corlife oHG), a decellularized human aortic valve used clinically. We tested the materials in THP-1 cells ^21^ and in donor-matched monocyte-derived macrophages, PBMCs and whole blood, using a sterile needle as the negative control (Fig. 2a). Whole-blood and PBMC supernatants and cell pellets were recovered for cytokine measurement and RNA extraction, respectively (Supplementary Fig. 2a). Primary-cell assays and RNA-seq included three donors per preparation. None of the three materials increased IL-8, IL-1β, or IFN-α concentrations in THP-1 cells or monocyte-derived macrophages, although both systems responded to a dsRNA control stimulus, a RIG-I ligand^22^. PBMCs and whole blood detected pronounced IL-8 and IL-1β responses to the in-house preparations. Whole blood also revealed IFN-α release after exposure to all three materials, while concentrations remained low in PBMCs (Fig. 2b).

**Figure 2.**
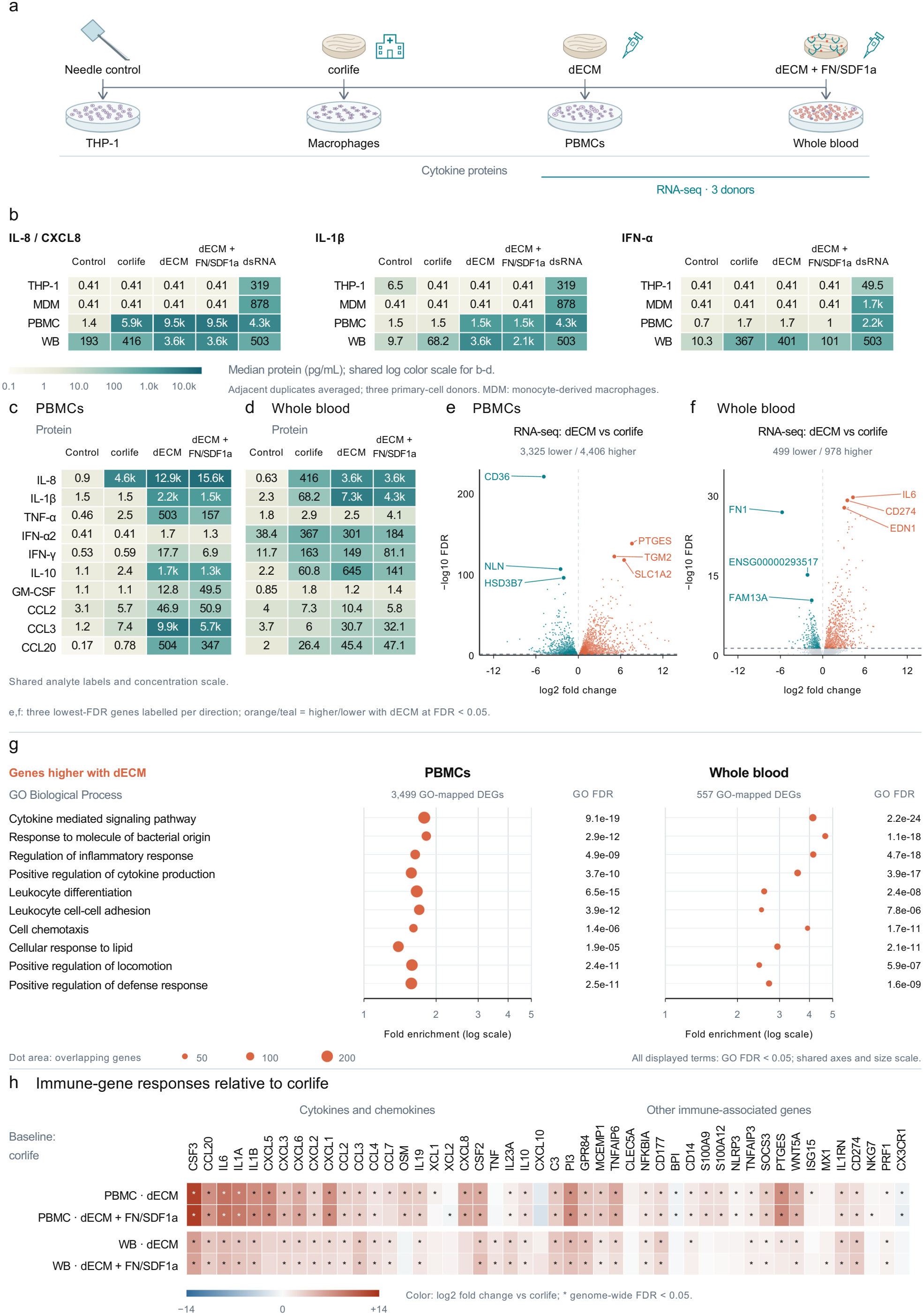
Immune responses to clinical and in-house human valve dECM. (a) corlife, uncoated dECM and fibronectin/SDF1α-coated dECM were tested in THP-1 cells, macrophages, PBMCs and whole blood (WB), with sterile-needle controls. Primary-cell assays and RNA-seq used three donors per preparation. (b–d) Cytokine concentrations across four systems (b), PBMCs (c), and WB (d). Tiles show medians of three duplicate-pair means (pg/mL) on a shared logarithmic scale; k = 1,000. (e,f) Donor-paired DESeq2 comparisons of dECM versus corlife in PBMCs (e) and WB (f). Orange/teal indicate higher/lower expression at genome-wide Benjamini–Hochberg FDR < 0.05; gray indicates nonsignificance. The three lowest-FDR genes per direction are labeled. (g) GO enrichment of dECM-upregulated genes. Dot position, area, and adjacent values indicate fold enrichment, overlapping gene count, and FDR, respectively. One-sided hypergeometric tests used preparation-specific tested, GO-annotated backgrounds, with Benjamini–Hochberg correction across all terms, directions, and preparations. (h) Log₂ fold changes for 48 selected immune-associated genes in uncoated and coated dECM versus corlife. *Genome-wide FDR < 0.05.

Expanded cytokine profiles distinguished the in-house preparations from corlife (Fig. 2c,d). Median IL-1β concentrations after exposure to uncoated dECM versus corlife were 2,241 versus 1.5 pg/mL in PBMCs and 7,299 versus 68.2 pg/mL in whole blood. TNF-α release after exposure to in-house dECM was prominent in PBMCs but remained low in whole blood. Coated dECM produced lower median IL-1β and IL-10 concentrations than uncoated dECM in both preparations, while IL-8 remained high.

Principal component analysis separated PBMCs from whole blood and distinguished both in-house preparations from Corlife within each preparation, with similar distributions for uncoated and coated dECM (Supplementary Fig. 2c–e). Donor-paired RNA-seq analysis identified broad transcriptional differences between uncoated dECM and Corlife. At a genome-wide Benjamini–Hochberg false discovery rate (FDR) below 0.05, 7,731 genes were differentially expressed in PBMCs (4,406 higher and 3,325 lower with dECM), compared with 1,477 in whole blood (978 higher and 499 lower). Genes with the strongest statistical evidence for higher expression included *PTGES* and *TGM2* in PBMCs and *IL6*, *CD274,* and *EDN1* in whole blood (Fig. 2e,f).

GO Biological Process analysis of genes upregulated with dECM versus Corlife identified enrichment of cytokine-mediated signaling, regulation of inflammatory responses, cytokine production, and cell chemotaxis in both preparations (FDR < 0.05; Fig. 2g).

Comparison of selected immune-associated genes against the Corlife baseline showed that both uncoated and coated dECM increased *IL6*, *IL1A*, *IL1B,* and *CCL20* expression in PBMCs and whole blood (all genome-wide FDR < 0.05; Fig. 2h). *TNF* expression was higher with both in-house preparations in whole blood, whereas neither contrast reached significance in PBMCs. Thus, the in-house materials remained immunostimulatory in PBMCs and whole blood despite low measured endotoxin levels (Fig. 1g). FN/SDF-1α coating lowered but did not eliminate these responses.

### Xenogeneic valve materials elicit stronger inflammatory responses in whole blood

We next compared human aortic dECM (corlife) with two clinically used xenogeneic valve materials: bovine pericardium from the surgical Carpentier-Edwards PERIMOUNT Magna Ease valve and porcine pericardium from the ACURATE neo transcatheter aortic valve.

Endotoxin levels in all three clinical materials were below the assay’s detection limit (Supplementary Fig. 2b). Both xenogeneic materials elicited higher median IL-8, IL-1β and CXCL10 concentrations in whole blood than corlife (Fig. 3a–c). In PBMCs, corlife yielded the highest median IL-8 and CXCL10 concentrations. IL-8 concentrations were modest in THP-1 cells and monocyte-derived macrophages, while IL-1β and IFN-α remained low across all three materials in these systems.

**Figure 3.**
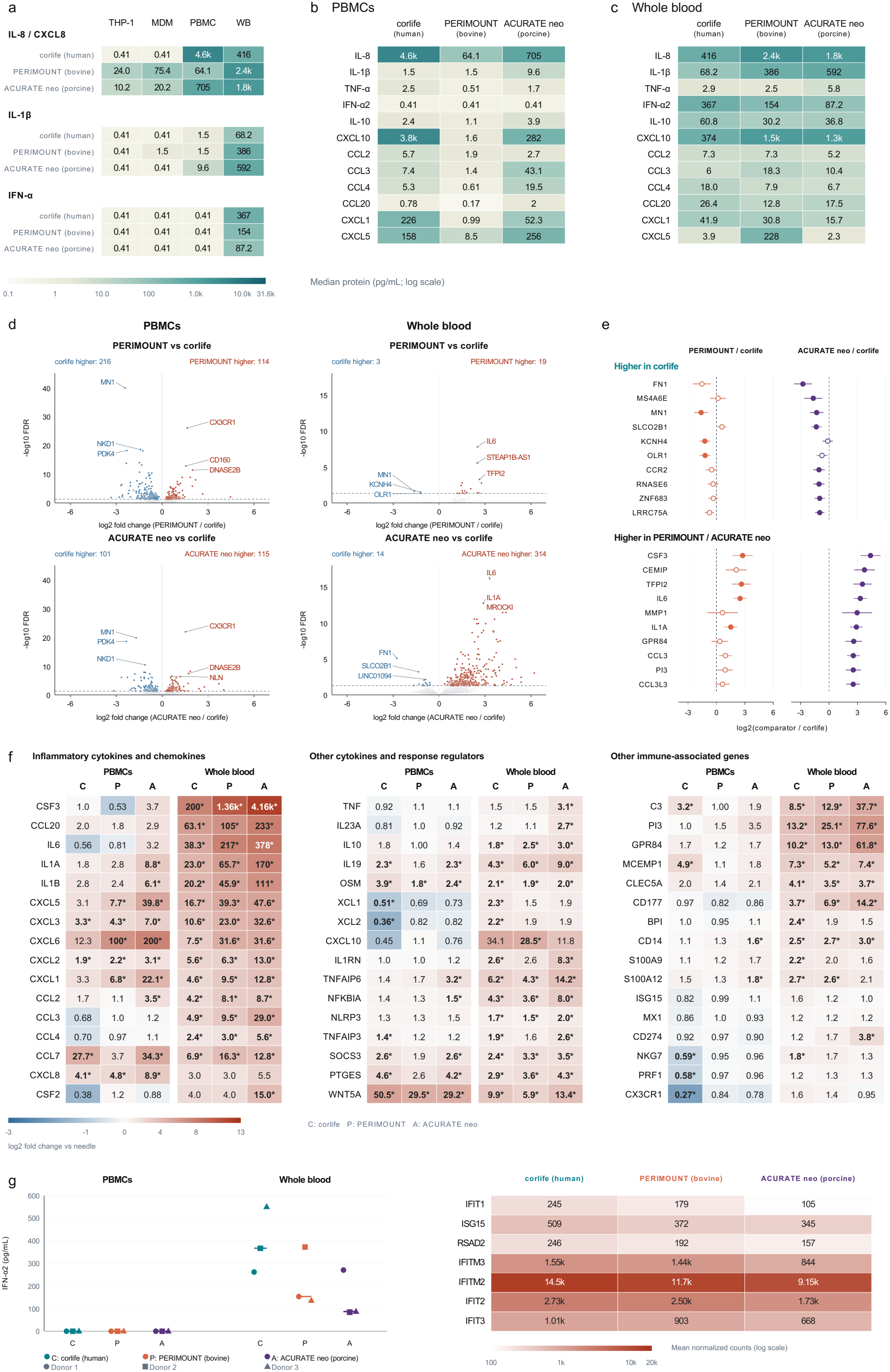
Immune responses to human and xenogeneic valve materials. corlife comprises human aortic dECM; PERIMOUNT and ACURATE neo comprise bovine and porcine pericardium, respectively. (a–c) Cytokine concentrations across THP-1 cells, monocyte-derived macrophages, PBMCs, and whole blood (WB; a), with expanded profiles for PBMCs (b) and WB (c). Tiles show median concentrations after averaging technical duplicates (pg/mL; logarithmic color scale). (d) Donor-paired DESeq2 comparisons of PERIMOUNT and ACURATE neo versus corlife. Red and blue indicate significantly higher and lower expression, respectively; gray indicates non-significance. Dashed lines mark genome-wide Benjamini–Hochberg FDR = 0.05. (e) Twenty WB genes, comprising the ten largest expression differences in each direction among qualifying comparisons (FDR < 0.05; mean normalized counts ≥ 10). Points show log₂ fold changes relative to corlife with 95% Wald confidence intervals; filled/open symbols indicate FDR < 0.05/≥ 0.05. (f) Expression of 48 immune-associated genes relative to sterile-needle controls. Numbers show fold changes; colors show log₂ fold changes. *Genome-wide FDR < 0.05. (g) IFN-α2 concentrations in PBMCs and WB, with individual duplicate-averaged measurements and median bars, alongside mean normalized WB counts for seven selected interferon-stimulated genes. Primary-cell assays and RNA-seq used three donors per preparation. C, P and A denote corlife, PERIMOUNT and ACURATE neo; k = 1,000.

Relative to needle controls, donor-paired RNA-seq analysis identified 733, 76 and 299 differentially expressed genes with corlife, PERIMOUNT and ACURATE neo, respectively, in PBMCs, and 2,100, 707 and 1,101 in whole blood (FDR < 0.05; Supplementary Fig. 3a–f).

Protein-coding genes predominated in the PBMC DEG sets (Supplementary Fig. 3i). In whole blood, corlife’s larger DEG set included more upregulated protein-coding genes (905 versus 326 and 549) and substantially more downregulated long noncoding RNAs (567 versus 134 and 92) than PERIMOUNT and ACURATE neo, respectively (Supplementary Fig. 3j).

All three materials increased whole-blood expression of *IL6*, *IL1A*, *IL1B* and *CCL20* relative to needle controls, with the largest fold-change estimates observed with ACURATE neo (Fig. 3f). Whole-blood *IL6* expression increased 38-fold with corlife, 217-fold with PERIMOUNT and 378-fold with ACURATE neo. In PBMCs, significant induction of *IL1A* and *IL1B* was restricted to ACURATE neo, while *IL6* expression did not differ significantly from the needle control with any material.

GO Biological Process analysis identified enrichment of chemotaxis among upregulated genes with all three materials in both preparations. Cellular responses to lipids were also enriched with all three materials in PBMCs, while whole-blood responses shared enrichment of cytokine signaling, regulation of inflammatory responses and regulation of coagulation (Supplementary Fig. 3k,l).

Additional enrichment patterns distinguished the composition of the responses. In PBMCs, both xenogeneic materials showed enrichment of antimicrobial humoral responses. Corlife showed enrichment of cell-junction assembly, receptor internalization and negative regulation of SMAD signaling, including upregulation of *SMAD6* and *SMAD7*. Its downregulated genes were enriched for leukocyte-mediated cytotoxicity and phospholipase C-activating G protein-coupled receptor signaling (Supplementary Fig. 3k). In whole blood, corlife also showed enrichment of cytoplasmic translation, cell–matrix adhesion and positive regulation of sprouting angiogenesis (Supplementary Fig. 3l).

Direct comparisons between materials identified 330 differentially expressed genes between PERIMOUNT and corlife and 216 between ACURATE neo and corlife in PBMCs. In whole blood, the corresponding comparisons identified 22 and 328 genes, of which 19 and 314, respectively, were more highly expressed with the xenogeneic material (Fig. 3d). Both xenogeneic materials increased whole-blood expression of *CSF3*, *IL6* and *IL1A* relative to corlife (all FDR < 0.05; Fig. 3e). *CSF3* expression was 6.8-fold higher with PERIMOUNT and 20.8-fold higher with ACURATE neo; *IL6* expression was 5.7- and 9.9-fold higher, respectively. ACURATE neo also increased *CCL3*, *GPR84* and *MMP1* expression relative to corlife. Conversely, *MN1* expression was higher with corlife than with either xenogeneic material, while *FN1*, *SLCO2B1* and *CCR2* were more highly expressed with corlife than with ACURATE neo.

Direct comparison of PERIMOUNT and ACURATE neo identified one differentially expressed gene in PBMCs, *AKR1C1*, which was more highly expressed with PERIMOUNT. In whole blood, 66 genes were more highly expressed with ACURATE neo, while one, *SLCO2B1*, was more highly expressed with PERIMOUNT (Supplementary Fig. 3g,h).

Corlife yielded the highest median whole-blood IFN-α2 concentrations among the three clinical materials. IFN-α2 concentrations remained low in PBMCs (Fig. 3g). Mean normalized counts for the interferon-stimulated genes *IFIT1*, *ISG15*, *RSAD2*, *IFITM3*, *IFITM2*, *IFIT2* and *IFIT3* were also higher with corlife than with either xenogeneic material, although none of these direct gene comparisons reached FDR < 0.05.

## Discussion

The inflammatory activity detected in biological valve materials depended strongly on the assay system used. Laboratory-prepared human dECM elicited pronounced cytokine release and inflammatory transcriptional responses in PBMCs and whole blood despite low measured endotoxin levels and little cytokine release from monocyte-derived macrophages or THP-1 cells. Whole blood also distinguished the responses to clinical human, bovine, and porcine materials and revealed IFN-α release that remained low in conventional PBMC cultures.

For cardiovascular implants, whole blood provides a physiologically relevant model of the initial interaction between an exposed material and the recipient. It contains circulating leukocytes, platelets, and donor plasma, allowing recognition and amplification mechanisms that may be lost during cell isolation. Decellularized porcine valve tissue exposed to human plasma showed IgG deposition, classical complement activation, and adhesion of activated granulocytes.^11^ Other comparisons of decellularization protocols found residual inflammatory and thrombogenic activity during blood exposure despite histological cell removal.^12^ Whole-blood assays have also distinguished cytokine responses to other implant materials, and standardized stimulation has improved reproducibility across study centers.^13,14^

Whole blood and PBMCs detected distinct response profiles. PBMCs detected the inflammatory in-house preparations and showed more differentially expressed genes than whole blood in the comparison with corlife. TNF-α secretion was also prominent in PBMCs but low in whole blood. Conversely, corlife yielded the highest median PBMC IL-8 and CXCL10 concentrations among the clinical materials, whereas the xenogeneic materials yielded higher concentrations in whole blood. The bovine-porcine comparison identified 67 differentially expressed genes in whole blood and only one in PBMCs.

The discrepancy between conventional quality measurements and inflammatory activity was particularly marked for the in-house dECM. Reduced nuclear staining, lower total DNA content, decreased SDS in wash effluent, and low measured endotoxin accompanied strong IL-1β release and induction of inflammatory genes. Residual cellular material, including nucleic acids, may contribute to this activity.^4,5,6^ However, some responses may arise from the dECM itself, independently of residual contaminants. These findings raise fundamental questions about whether current assays are sufficiently sensitive, whether their acceptance thresholds are sufficiently stringent, and whether further reducing immune stimulation would improve clinical outcomes. Functional testing alongside biochemical measurements could distinguish preparations that appear similarly pure and determine whether additional purification reduces inflammatory activity. Relating these functional differences to outcomes *in vivo* would then help establish whether more stringent purification offers a clinical benefit. Surface functionalization reduced selected cytokine outputs but left substantial inflammatory activity in the in-house preparation. Median IL-1β concentrations were lower after FN/SDF-1α coating, whereas IL-8 remained high, and both coated and uncoated preparations increased inflammatory gene expression relative to corlife. FN/SDF-1α functionalization was associated with favorable graft outcomes in ovine implantation studies.^19^ These studies and the present experiments address complementary aspects of functionalization: cell recruitment and remodeling *in vivo*, and acute activation of human blood *ex vivo*. Evaluating coatings together with the underlying scaffold should therefore include blood responses as well as cell attachment and recruitment.

Among the clinical materials, PERIMOUNT and ACURATE neo induced higher whole-blood expression of *IL6*, *IL1A,* and *CSF3* than Corlife, with additional inflammatory differences for ACURATE neo. This may reflect differences in the immune response to human and xenogeneic materials but also to fixation protocols. In a study using human whole blood, native α-Gal-knockout porcine pericardium induced less complement and granulocyte activation than native wild-type tissue, whereas glutaraldehyde fixation increased these inflammatory responses but abolished activation of the coagulation cascade^23^. Patient observations and experimental studies have linked antibodies against xenogeneic glycans to bioprosthetic valve calcification^24^. The materials compared here differ in tissue type and processing as well as species origin, and their response profiles characterize these distinct preparations. The substantial difference between the two human dECM preparations further highlights the influence of material preparation on inflammatory activity.

Corlife’s broader transcriptional response combined shared chemotactic and inflammatory processes with adhesion, angiogenesis-related and translational responses (Supplementary Fig. 3k,l). In PBMCs, upregulation of genes involved in negative regulation of SMAD signaling coincided with downregulation of cytotoxicity-associated genes, suggesting concurrent immune regulation. The extensive downregulation of lncRNAs also contributed substantially to the whole-blood DEG count (Supplementary Fig. 3j), and most of these transcripts lacked GO annotation.

In whole blood, corlife elicited the highest median IFN-α2 concentrations among the clinical materials, together with higher mean expression of interferon-stimulated genes. This response suggests activation of nucleic-acid-sensing pathways^25^, raising the possibility that residual nucleic acids contribute to its immunostimulatory activity.

Decellularized human aortic allografts showed favorable five-year hemodynamic outcomes in the ARISE study.^2^ However, preformed antibody binding to decellularized homografts varied substantially among healthy individuals and between grafts^26^. During follow-up, antibody binding increased in some recipients who developed early signs of graft degeneration.^3^ Interindividual variation also provides a rationale for testing dECM and other biological valve materials with the prospective recipient’s blood before implantation. Future studies should test whether an individual’s blood response to candidate materials predicts subsequent valve performance. Previous attempts at preoperative matching based on antibody binding did not establish a relationship with subsequent early graft degeneration. Whether cytokine and transcriptional responses provide additional predictive information could be assessed by relating preimplantation measurements to valve function and durability during follow-up.

For basic research, unrecognized inflammatory activity in a scaffold can confound conclusions about matrix biology, seeded cells, or therapeutic functionalization. Screening independent material preparations would help distinguish effects of the intended intervention from variation in preparation quality. In animal implantation studies, functional testing with recipient-species blood offers a way to assess the material in its experimental setting, while human blood testing addresses its translational relevance. A pronounced inflammatory response should prompt investigation of the preparation before implantation. Historical early failure of porcine SynerGraft valves in children, associated with severe inflammation and incomplete decellularization, illustrates the consequences of inadequate material processing^27^.

For clinical development, whole-blood assays would require standardized blood handling, material exposure and incubation conditions, with performance evaluated across donors and manufacturing batches. However, a monocyte activation test using cryopreserved PBMCs and IL-6 detection has already undergone product-specific GMP validation^28^, setting precedents for this type of approach. Comparable product-specific validation would be needed for the broader cytokine and transcriptional readouts used here.

Whole-blood testing revealed inflammatory activity that was missed in macrophage cultures and distinguished the responses to human and xenogeneic clinical materials. Low measured endotoxin accompanied substantial inflammatory activity in the in-house preparations, demonstrating the additional information provided by functional blood assays. Incorporating these assays into material development and preclinical assessment would help identify inflammatory preparations, evaluate processing improvements, and characterize the host responses relevant to implantation.

## Materials and Methods

### Ethics and human samples

The whole-blood experiments were approved by the Ethics Committee of the Medical Faculty, University of Bonn (approval no. 031/18).

The use of human aortic valves was approved by the Institutional Ethics Board of the Medical Faculty, Heinrich-Heine-University, Düsseldorf, Germany (reference number: 4567).

### Valve materials and tissue preparation

The study compared in-house decellularized extracellular matrix (dECM) from human aortic valves, with and without fibronectin and stromal cell-derived factor-1α (SDF-1α) coating, with three clinical materials: decellularized human aortic valve tissue (Arise AV; corlife oHG, Hannover, Germany), porcine pericardium from the original ACURATE neo Aortic Bioprosthesis (Boston Scientific), and bovine pericardium from the Carpentier-Edwards PERIMOUNT Magna Ease Pericardial Aortic Bioprosthesis (model 3300TFX, 23 mm; serial no. 12732022; Edwards Lifesciences, Irvine, CA, USA). A sterile needle served as the negative control in the material exposure assays.

Arise AV is a cell-free human aortic-valve allograft authorized under product authorization number PEI.G.11766.01.1.^20^ Its manufacture involves detergent-based decellularization without cryopreservation^2^. According to the manufacturer, released allografts are supplied in sterile 0.9% NaCl and stored at 5 ± 3°C without freezing ^29^.

The ACURATE neo valve incorporates porcine pericardial leaflets treated using the BioFix anticalcification process^30^. Its inner and outer sealing skirts also comprise porcine pericardium, and the bioprosthesis is sterilized using buffered glutaraldehyde^31^.The PERIMOUNT Magna Ease valve is constructed from bovine pericardium treated using the ThermaFix process and preserved in buffered glutaraldehyde^32^.

### Decellularization, DNase treatment and surface functionalization of human aortic valve tissue

Human aortic valve tissue was decellularized in four consecutive 12 h cycles using 0.5% (w/v) sodium dodecyl sulfate (SDS), 0.5% (w/v) sodium deoxycholate and 0.05% (w/v) sodium azide in deionized water. Tissue was then washed in phosphate-buffered saline (PBS) supplemented with 1% penicillin/streptomycin for four 48 h cycles (192 h total), with fresh washing solution for each cycle. Following washing, tissue was cut into 5 mm diameter biopsies using a disposable biopsy punch (Kai Industries; cat. no. 48501). Biopsies were incubated with 10 µg/mL DNase I from bovine pancreas (Sigma-Aldrich; cat. no. D5025) for 2 h at room temperature under gentle shaking. DNase I was reconstituted in distilled water at 10 mg/mL and diluted 1:1,000 in PBS to prepare the working solution. Biopsies were rinsed in PBS for 15 min and stored in PBS supplemented with 1% penicillin/streptomycin at 4°C until further use.

For combined surface functionalization, biopsies were sequentially incubated with human plasma-derived fibronectin (50 µg/mL; Sigma-Aldrich; cat. no. F1056) and stromal cell-derived factor-1α (SDF-1α; 0.5 µg/mL), each for 24 h at 37°C. Biopsies were rinsed with PBS between coating steps and after the second incubation.

### Histology and biochemical characterization

#### Histological assessment

Native and decellularized human aortic valve tissue was examined by hematoxylin and eosin (H&E) staining using Gill III hematoxylin (Sigma-Aldrich; cat. no. 1.05174) and Eosin G (yellowish; C.I. 45380; Merck Certistain; cat. no. 1.15935.0025). Cryosections were fixed in 4% paraformaldehyde (Roti Histofix) for 5 min at room temperature, stained with hematoxylin for 1 min, washed in distilled water for 1 min, differentiated in 4–5% acetic acid for 1 min, rinsed in distilled water for 1 min and washed under running tap water for 2 min. Sections were incubated in 70% ethanol for 1 min and in Eosin G for 12–15 min (12 min for freshly prepared solution). Sections were dehydrated through 70%, 96% and 100% ethanol for 1 min per step, with two changes each of 96% and 100% ethanol, cleared twice in xylene for 1 min and mounted using Roti Histo Kit II.

#### DAPI staining

Tissue biopsies were fixed in 4% paraformaldehyde (Roti Histofix) for 10 min at room temperature, washed with Dulbecco’s phosphate-buffered saline (DPBS) and incubated with 1 µg/mL DAPI (Sigma-Aldrich; cat. no. 32670-5MG-F) for 20 min at room temperature in the dark. After washing with DPBS, biopsies were mounted using CV Ultra mounting medium and imaged with a Keyence BZ-X800 microscope.

#### DNA quantification

Three biopsies from each group were weighed individually, and DNA was extracted using the QIAamp DNA Mini Kit (QIAGEN; cat. no. 51304) according to the manufacturer’s instructions. Tissue samples of up to 25 mg were minced and lysed in 180 µL Buffer ATL with 20 µL Proteinase K at 56°C for 2–3 h with occasional vortexing. Buffer AL (200 µL) was added, followed by incubation at 70°C for 10 min and addition of 200 µL ethanol (96–100%). Lysates were loaded onto QIAamp Mini spin columns and centrifuged at 6,000 × g for 1 min. Columns were washed with 500 µL Buffer AW1 (6,000 × g, 1 min) and 500 µL Buffer AW2 (20,000 × g, 3 min), followed by a further centrifugation at 20,000 × g for 1 min. DNA was eluted in 200 µL Buffer AE after a 1 min incubation at room temperature and centrifugation at 6,000 × g for 1 min. DNA concentration was measured using an Infinite M1000 Pro plate reader (Tecan), with 2 µL per sample measured in duplicate and Buffer AE as the blank. Total DNA content was calculated from the concentration and elution volume, normalized to the corresponding wet tissue weight and expressed as ng DNA/mg wet tissue.

#### Collagen quantification

Total collagen was measured using the QuickZyme Total Collagen Assay Kit (QuickZyme Biosciences; cat. no. QZBTOTCOL1), which quantifies hydroxyproline after acid hydrolysis. Wet tissue (20–30 mg) was hydrolyzed in 1 mL of 6 M HCl at 95°C for 20 h in screw-capped tubes. The collagen standard (1,200 µg/mL) was mixed 1:1 with 12 M HCl and hydrolyzed under the same conditions. After cooling to room temperature, samples were centrifuged at 13,000 × g for 10 min, and supernatants were diluted with demineralized water to 4 M HCl. Diluted hydrolysates or serially diluted standards (35 µL) were added to a 96-well plate in duplicate and mixed with 75 µL assay buffer. After 20 min at room temperature on an orbital shaker, 75 µL freshly prepared detection reagent was added. Plates were incubated at 60°C for 1 h, and absorbance was measured at 570 nm. Collagen content was calculated from the collagen standard curve.

#### Elastin quantification

Total elastin was measured using the Fastin Elastin Assay (Biocolor, UK) according to the manufacturer’s instructions. Wet tissue (10–20 mg) was extracted with 750 µL of 0.25 M oxalic acid at 100°C for 60 min with shaking at 8 rpm. After cooling to room temperature, samples were centrifuged at 13,000 × g for 10 min, and supernatants containing α-elastin were collected. Extraction was repeated twice with fresh 750 µL aliquots of oxalic acid, and all three extracts were retained. α-Elastin standards (0, 50, 125, 250, 500 and 750 µg/mL) were prepared in 0.25 M oxalic acid. Extracts and standards were mixed with Elastin Precipitating Reagent for 15 min and centrifuged at >13,000 × g for 10 min. Supernatants were discarded, and precipitates were incubated with 1 mL Dye Reagent for 90 min on a mechanical shaker. After centrifugation at >13,000 × g for 10 min, bound dye was released with 250 µL Dye Dissociation Reagent. After 10 min, 100 µL was transferred to a 96-well plate, and absorbance was measured at 513 nm. Elastin content was calculated from the α-elastin standard curve, accounting for tissue weight and total extraction volume.

### Fluorescence visualization of fibronectin and SDF-1α coating

#### Fibronectin labeling

Human plasma-derived fibronectin (Sigma-Aldrich; cat. no. F1056; approximate molecular weight 450 kDa) was conjugated with Alexa Fluor 488 NHS ester (Thermo Fisher Scientific; cat. no. A20000). Fibronectin stock (0.5 mg/mL) was diluted in PBS to 50 µg/mL. Sodium bicarbonate stock (1 M, pH 8.7) was added to a final concentration of 0.1 M, and the reaction pH was adjusted to 7.3–8.0. Alexa Fluor 488 NHS ester was dissolved in anhydrous DMSO at 10 µg/µL and diluted 1:100 in anhydrous DMSO. For each 1 mL of fibronectin solution containing 50 µg protein, 7.2 µL of diluted dye (0.72 µg) was added, giving an initial dye-to-protein molar ratio of 10:1. The mixture was incubated for 1 h at room temperature under gentle rotation and protected from light. Unreacted dye was removed by overnight membrane dialysis against PBS (pH 7.3) at room temperature under gentle rotation and protected from light. The membrane was pre-soaked in PBS for 5–10 min before loading.

#### Coating for imaging

Individual decellularized biopsies were immersed in 300 µL Alexa Fluor 488-labeled fibronectin (50 µg/mL in PBS) in 0.5 mL microcentrifuge tubes and incubated at 37°C for 24 h in the dark. Biopsies were rinsed with PBS for 5 min at room temperature, immersed in 300 µL SDF-1α (3.2 µg/mL in PBS) and incubated at 37°C for 24 h in the dark. Biopsies were then rinsed with PBS and cryo-embedded for immunofluorescence analysis.

#### Immunofluorescence staining

Cryosections (5 µm) were fixed in 4% paraformaldehyde for 10 min at room temperature, washed with PBS and permeabilized with 0.25% Triton X-100 for 10 min at room temperature. Sections were blocked with 5% bovine serum albumin for 1 h and washed with PBS containing 0.1% Tween-20. SDF-1α was detected using rabbit anti-SDF-1α antibody (Abcam; cat. no. ab9797; 1:100) for 1 h at 37°C. After washing with PBS containing 0.1% Tween-20, Alexa Fluor 635-conjugated goat anti-rabbit IgG (Thermo Fisher Scientific; cat. no. A31576; 1:200) was applied for 45 min at 37°C in a humidified chamber protected from light. Sections were washed and mounted using VECTASHIELD antifade mounting medium containing DAPI. Fibronectin was visualized by its Alexa Fluor 488 label, and SDF-1α by indirect immunofluorescence with Alexa Fluor 635. Images were acquired by fluorescence microscopy.

### Residual detergent and endotoxin testing

Residual SDS in wash effluent was quantified using a methylene blue-based colorimetric extraction assay adapted from Ghorbani et al^33^. Methylene blue (0.0125%, w/v) was prepared in distilled water. An SDS stock solution (10 mg/mL) was serially diluted to prepare standards ranging from 10 to 0.078 mg/mL, with a zero-SDS control. Each standard or effluent sample (10 µL) was mixed with 1 mL methylene blue solution and vortexed for 1 min. Chloroform (2.02 mL) was added, followed by vortexing for 1 min and incubation for 30 min at room temperature. The lower chloroform phase was collected, and absorbance was measured at 650 nm. SDS concentrations were calculated by linear regression against the standard curve. Effluent collected immediately after decellularization and after completion of washing was analyzed.

Endotoxin was quantified in the in-house dECM preparations and the three clinical materials (corlife, PERIMOUNT and ACURATE neo) using the Pierce Chromogenic Endotoxin Quant Kit (Thermo Fisher Scientific; cat. no. A39552), an endpoint chromogenic Limulus amebocyte lysate (LAL) assay, according to the manufacturer’s instructions. Lipopolysaccharide served as a positive control at 150 pg/mL for the in-house dECM experiment (Fig. 1g) and 50 pg/mL for the clinical-material experiment (Supplementary Fig. 2b). The clinical-material assay used the 0.1–1.0 EU/mL working range, with a lower assay limit of 0.1 EU/mL. The 0.5 EU/mL reference concentration was derived from a maximum of 20 EU per implanted valve, assuming a 10 g valve, a 50 mg punch biopsy, and a 200 µL elution volume.

### THP-1 cell culture and stimulation

THP-1 cells (ATCC TIB-202) were maintained in RPMI 1640 supplemented with 10% fetal bovine serum, 1 mM sodium pyruvate, 1 mM non-essential amino acids, 100 U/mL penicillin and 100 µg/mL streptomycin, as previously described.^34^ Cells were exposed to the indicated valve materials, with a sterile needle as the negative control. For the positive control, the double-stranded RNA RIG-I agonist IVT4 (200 ng/mL) was delivered using Lipofectamine 2000 (Thermo Fisher Scientific).^35^

### Monocyte-derived macrophage differentiation and stimulation

CD14-positive monocytes were isolated from human PBMCs using CD14 MicroBeads (Miltenyi Biotec) according to the manufacturer’s instructions, as previously described.^34^ Monocytes were differentiated into macrophages with 100ng/mL macrophage colony-stimulating factor (M-CSF) for 6 days. The macrophages then were exposed to the indicated valve materials. A sterile needle served as the negative control, and IVT RNA delivered with Lipofectamine 2000 served as the RIG-I positive control.^22^

### Whole blood assay

Peripheral blood was collected into lithium-heparin tubes and used within 2 h of collection. For each condition, 1 mL of blood was aliquoted into a protein low-binding tube and exposed to the indicated test material. A sterile needle served as the control in all experiments. Tubes were inverted two to three times and incubated for 20 h at 37°C in 5% CO₂ in a tilted position to maximize gas exchange. At the 20 h time point, supernatants and cell pellets were collected for cytokine measurement and RNA extraction, respectively, as described below.

### PBMC isolation and assay

Peripheral blood mononuclear cells (PBMCs) were isolated by Ficoll density-gradient centrifugation, followed by erythrocyte lysis with BD Pharm Lyse (BD Biosciences). PBMCs were cultured in RPMI 1640 supplemented with 10% fetal calf serum, 1 mM L-glutamine, 100 U/mL penicillin and 100 µg/mL streptomycin, as previously described.^35^ PBMCs were exposed to the indicated valve materials for 20 h under the same incubation conditions as whole blood. The cell number per condition approximated the number of PBMCs in 1 mL of whole blood. A sterile needle served as the negative control. Supernatants and cell pellets were collected for cytokine measurement and RNA extraction, respectively.

### Supernatant processing and cytokine measurements

After incubation, samples were centrifuged at 500 × g for 10 min at room temperature. The supernatant was transferred to a fresh tube and centrifuged at 2,000 × g for 10 min at room temperature. The clarified supernatant was transferred to a new tube and supplemented with EDTA (pH 7.4) and a protease inhibitor (Roche), then aliquoted and stored at −80°C until cytokine analysis.

The whole-blood and PBMC cytokine profiles included measurements from multiplex bead-based chemokine panels and the LEGENDplex Human Anti-Virus Response Panel and Human Proinflammatory Cytokine Panel (BioLegend), both 13-plex bead-based immunoassays analyzed by flow cytometry. The panels were used according to the manufacturers’ instructions.

### Cell pellet processing and RNA extraction

For RNA preparation from whole blood, the cell pellet obtained after the first centrifugation was transferred to a 15 mL tube. Ten volumes of chilled ammonium–chloride–potassium (ACK) lysis buffer were added, and the suspension was mixed by inversion and incubated on ice for 5–10 min until clear red. Cells were pelleted at 500 × g for 5 min, and the supernatant was discarded. ACK lysis was repeated once if residual erythrocytes remained. The pellet was washed with phosphate-buffered saline and centrifuged again, then lysed in 350 µL of RLT buffer and vortexed thoroughly before RNA extraction. Total RNA was extracted using an RNeasy kit (QIAGEN), which uses silica-membrane purification, according to the manufacturer’s instructions.

Recorded RNA integrity number equivalents (RINe) ranged from 4.3 to 8.0 for whole blood and from 7.2 to 9.3 for PBMCs.

### RNA sequencing and read processing

RNA-sequencing analysis included 36 libraries from whole blood and PBMCs, representing three donors under six conditions in each preparation. Donor identity was retained throughout the analysis to account for matched sampling.

Libraries were prepared using the Watchmaker RNA Library Prep kit with rRNA and globin depletion according to the Polaris protocol. Library preparation and sequencing on a NovaSeq 6000 platform were performed by the NGS Core Facility Bonn.

Raw read quality was assessed using FastQC v0.12.1. Adapter sequences and poly-G tails were trimmed using fastp v1.4.0, with a minimum poly-G length of 10 nucleotides and a minimum retained read length of 35 nucleotides. Read quality was reassessed after trimming.

Trimmed reads were aligned to the GRCh38 primary assembly using STAR v2.7.10b and GENCODE v50 primary-assembly gene annotation. The reference index was generated using STAR v2.7.11b. Reverse-stranded gene-level counts from STAR GeneCounts were used for differential expression analysis.

### Differential gene expression and principal component analysis

Whole blood and PBMCs were modeled separately with DESeq2 using donor-paired models (∼ donor + condition). Each model included six conditions across three donors. Genes were retained if they had at least 10 raw counts in at least three samples within the preparation. Size factors were determined by the median-of-ratios method. All 36 libraries were retained, including a whole-blood needle control flagged for trimming loss, elevated multimapping and 3′ coverage bias, and an ACURATE neo PBMC library flagged for a possible non-human read signal. Human-aligned gene counts were used throughout.

Each material was tested against the sterile needle control. Direct contrasts compared uncoated and coated in-house dECM with corlife and compared the clinical materials pairwise. Wald-test P values were adjusted by the Benjamini–Hochberg method within each genome-wide contrast. Genes with adjusted P < 0.05 were considered differentially expressed. Direct contrasts for the figure analyses were extracted from the saved fitted models in R v4.5.2 with DESeq2 v1.48.2. Gene biotypes were assigned from GENCODE v50 and grouped as protein-coding genes, long noncoding RNAs (lncRNAs), and other biotypes for Supplementary Fig. 3i,j.

Principal component analysis was performed on the 500 most variable genes after variance-stabilizing transformation. Analyses were conducted for all 36 samples together and separately for the 18 PBMC and 18 whole blood samples.

### Functional enrichment analysis

Gene Ontology (GO) Biological Process overrepresentation analysis for Figure 2g used genes differentially expressed between uncoated in-house dECM and corlife (DESeq2 adjusted P < 0.05). Upregulated and downregulated genes were tested separately in each preparation. Gene identifiers were matched to MSigDB 2026.2.Hs GO Biological Process sets were matched by exact gene symbol. Symbols shared by more than one Ensembl gene identifier were excluded. The background for each preparation comprised genes with a numeric adjusted P value for the contrast, a unique gene symbol, and GO Biological Process annotation.

Gene sets with 15–500 genes in the corresponding background were tested using one-sided hypergeometric tests. The Benjamini–Hochberg correction covered all 13,390 tests across terms, directions, and preparations. Fold enrichment was calculated by dividing the proportion of input genes in a term by the proportion of background genes in that term. For display, significant terms were selected in order of adjusted P-value, up to six per group, omitting terms with Jaccard similarity > 0.5 to a term already selected for that group.

GO Biological Process overrepresentation analysis was also performed for corlife, PERIMOUNT and ACURATE neo versus their needle controls, with upregulated and downregulated DEGs analyzed separately in PBMCs and whole blood (Supplementary Fig. 3k,l). The same gene-symbol mapping, gene-set size limits, and hypergeometric tests were used. Each background comprised genes with finite adjusted P values and log₂ fold changes in the corresponding contrast, unique gene symbols, and GO annotation. Benjamini–Hochberg correction was applied across all GO terms, materials, and expression directions within each preparation. A separate within-list correction and a sensitivity analysis using genes testable in all three material contrasts were also performed.

For display in Supplementary Fig. 3k,l, terms representing shared responses and adhesion, angiogenesis, translation, SMAD regulation, and cytotoxicity were supplemented by up to one additional term per material, preparation, and expression direction. Additional terms required FDR < 0.05 under both corrections, at least five overlapping DEGs, and greater fold enrichment than in both other materials. Candidates were ranked by pooled FDR, then raw P-value. Terms were excluded when their contributing DEG sets overlapped with an existing display term at Jaccard similarity ≥ 0.5 or at ≥ 75% of the smaller set, with the latter criterion applied when both sets contained at least five genes. Terms were selected independently for each material, and the union was displayed for all three materials.

### Statistical analysis

Biochemical measurements in Figure 1 were compared using two-sided unpaired t-tests for DNA, collagen, elastin and endotoxin, and a two-sided paired t-test for pre- and post-wash SDS concentrations. Quantitative data in Figure 1 are shown as means with standard deviations. The analyses included 11 measurements per group for DNA, three per group for collagen and elastin, eight paired measurements for SDS, and five per group for endotoxin.

Cytokine concentrations were summarized descriptively in pg/mL. For monocyte-derived macrophages, PBMCs, and whole blood, available measurements within each technical duplicate pair were averaged, and the median was calculated across the three donor means. The THP-1 summary in Figure 2b was calculated as the median of three means obtained from six measurements grouped in pairs. The heatmaps display concentrations on a logarithmic scale. Measurements flagged as excluded in the source data were omitted from the display and summaries.

## Acknowledgements

We thank the blood and tissue donors for their contributions to this study and the NGS Core Facility Bonn for RNA library preparation and sequencing. We thank Regina Kemp for expert technical assistance.

## Author Contributions

**Felix Dominick:** Investigation; Formal analysis; Writing – original draft; Writing – review & editing.

**Victory Ashonibare:** Investigation; Formal analysis; Writing – review & editing.

**Sofia Soler:** Investigation; Formal analysis; Writing – review & editing.

**Christian Hagen:** Investigation.

**Sebastian Zimmer:** Resources; Writing – review & editing.

**Georg Nickenig:** Conceptualization; Resources; Writing – review & editing.

**Elvira Weber:** Formal analysis; Supervision; Writing – review & editing.

**Artur Lichtenberg:** Supervision; Funding acquisition; Writing – review & editing.

**Hug Aubin:** Conceptualization; Formal analysis; Resources; Supervision; Funding acquisition; Writing – review & editing.

**Eva Bartok:** Conceptualization; Investigation; Formal analysis; Supervision; Funding acquisition; Writing – original draft; Writing – review & editing.

## Consent for publication

Not applicable.

## Data availability

Data will be made available upon reasonable request to the corresponding author.

**Supplementary Figure 2. Whole-blood assay workflow, endotoxin testing and RNA-seq PCA.** (a) Whole-blood assay workflow showing recovery of supernatants for cytokine measurements and cell pellets for RNA extraction. (b) Endotoxin concentrations in corlife, ACURATE neo and PERIMOUNT samples and an LPS control (50 pg/mL). The dotted line indicates 0.5 EU/mL. (c–e) Principal component analysis of combined samples (c, n = 36), PBMCs (d, n = 18) and whole blood (e, n = 18). Colors indicate experimental conditions; symbols distinguish sample types in c and donors in d and e. Colored outlines group the three donors for each condition and sample type.

**Supplementary Figure 3. Transcriptomic responses to corlife, PERIMOUNT, and ACURATE neo in PBMCs and whole blood. (a–f)** Volcano plots comparing corlife, PERIMOUNT and ACURATE neo with needle controls in PBMCs **(a–c)** and whole blood **(d–f)**. **(g,h)** Direct comparisons of PERIMOUNT versus ACURATE neo in PBMCs and whole blood, respectively. Red and blue indicate significantly higher and lower expression, respectively (FDR < 0.05); gray indicates nonsignificant genes. **(i,j)** Differentially expressed gene counts in PBMCs and whole blood, respectively. Left and right bars show downregulated and upregulated genes. Colors distinguish protein-coding genes, long noncoding RNAs, and other biotypes. **(k,l)** GO Biological Process enrichment in PBMCs and whole blood, respectively. Panel k shows upregulated and downregulated gene sets, with the downregulated section shaded gray; panel l shows upregulated gene sets. Horizontal position indicates fold enrichment; the dashed line marks 1. Blue, orange, and green represent corlife, PERIMOUNT, and ACURATE neo, respectively. Filled circles indicate FDR < 0.05; open circles indicate FDR ≥ 0.05. PBMCs, peripheral blood mononuclear cells; GO, Gene Ontology; FDR, false discovery rate.

