## Supplementary Figure 2 for "Whole-blood and PBMC-based assays reveal hidden inflammatory responses to decellularized materials for heart valve replacement"

**a** **Whole-blood assay**

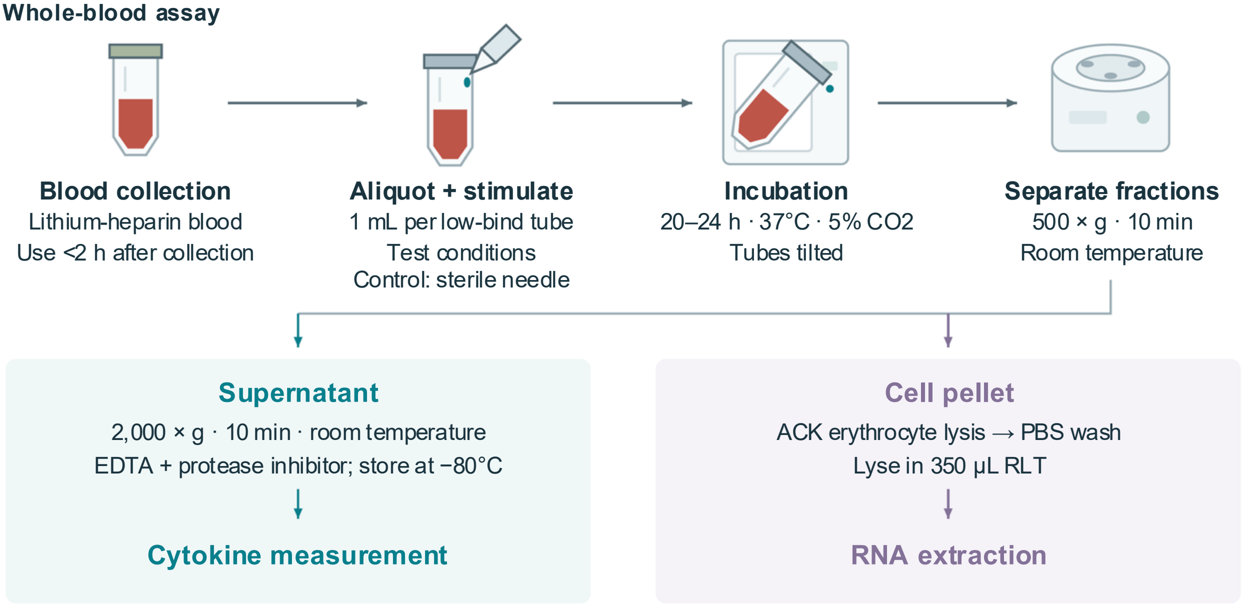


Supernatant and cellular RNA are recovered from the same whole-blood sample.

**b** **Endotoxin testing**

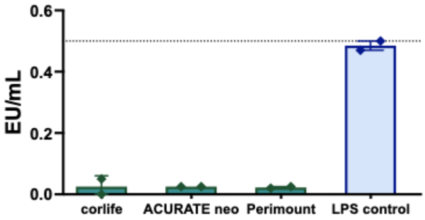


**c** **RNA-seq PCA: combined**

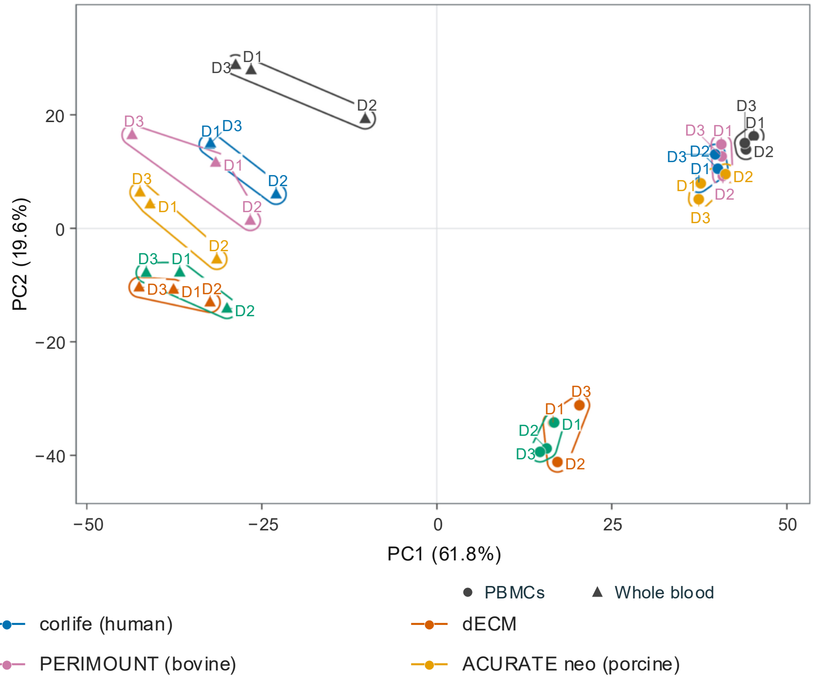


**d** **RNA-seq PCA: PBMCs**

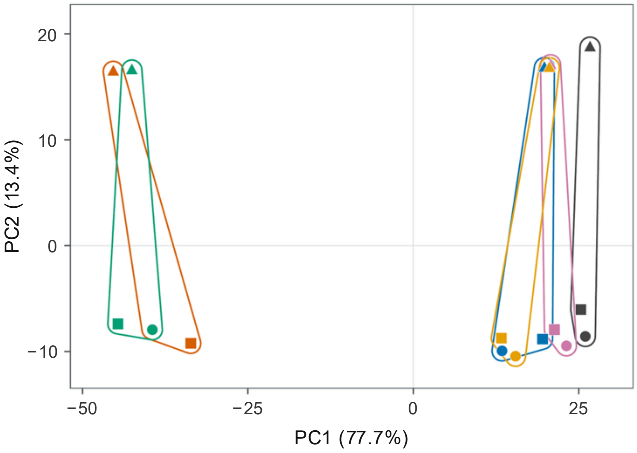


**e** **RNA-seq PCA: whole blood**

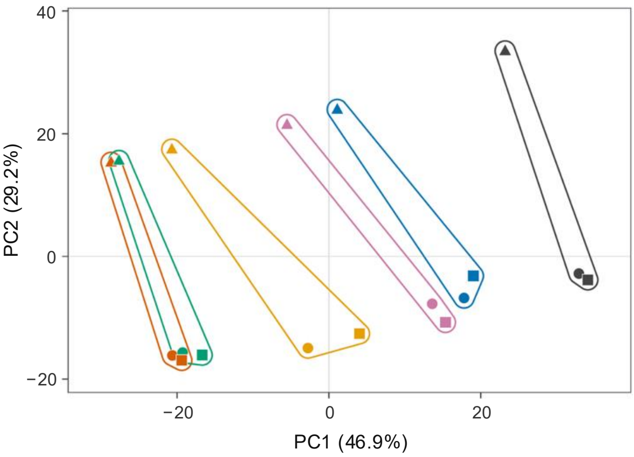


● D1 ▲ D2 ■ D3
