## Supplementary figures and images for "Whole-blood and PBMC-based assays reveal hidden inflammatory responses to decellularized materials for heart valve replacement"

### Supplementary Figure 3

#### Supplementary Figure 3

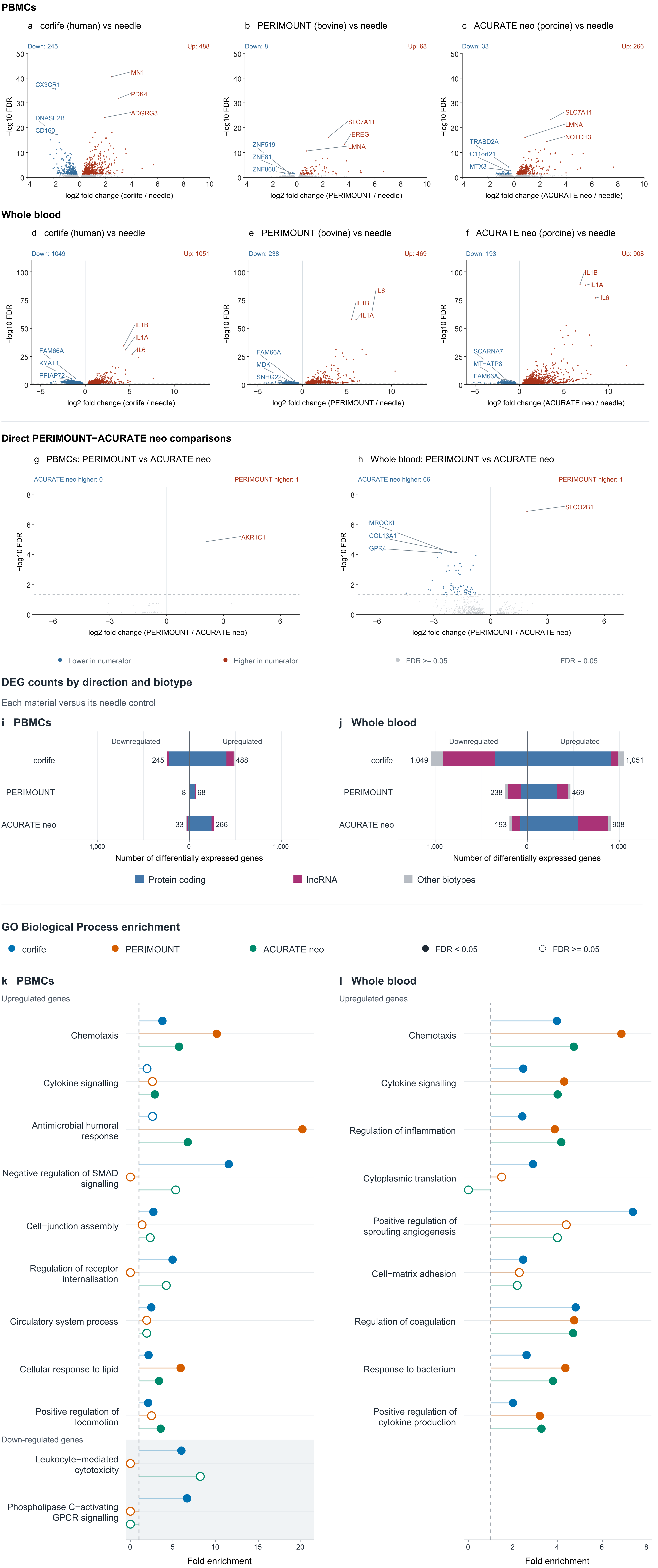
